# When Does a Second Sequencing Technology Help? Late Fusion of Technology-Specific DeepVariant Models under Reduced Coverage

**DOI:** 10.64898/2026.12.13.772561

**Authors:** Javier Lázaro, Luisa Meseguer, Mario Solís, Alejandro Borrallo, Elena Álvarez

**Affiliations:** FSAS International Quantum Center, Fujitsu, Spain; Fujitsu Technology Solutions, Center of Excellence Data Intelligence, Spain

**Author notes:** Corresponding author: Javier Lázaro.

## Abstract

Deep-learning variant callers such as DeepVariant are already highly accurate at standard sequencing coverage, which raises a practical question: when does a second sequencing technology still add value? We evaluate a modular late-fusion strategy for Illumina short reads and Oxford Nanopore Technologies (ONT) long reads. Each technology is processed by its own, unmodified DeepVariant model, and lightweight classification heads combine their outputs afterwards. The evaluation uses Genome in a Bottle samples with a held-out individual and coverage from 40× to 5×, and is performed offline on the candidates generated by DeepVariant. Fusion reduces classification errors at every coverage. The gain is small at 40×, where few errors remain, and grows as coverage decreases: at 5× in the ONT view, the median number of misclassified candidates falls from 9,825 with a single-technology head to 3,420 with fusion. Most of the gain occurs at candidates shared across technologies. Fusing only the genotype probabilities of the two models is competitive down to 10× but less stable at 5×, where a head that fuses their internal representations, with a separate output for each availability group, is the most stable. These findings support late fusion as a modular approach to combining existing technology-specific callers, while leaving its end-to-end impact on variant calling to future evaluation.

## 1 Introduction

Germline small-variant calling is a central step in genomic analysis, and its difficulty depends on the sequencing technology, the available coverage and the genomic context. Deep-learning callers, and DeepVariant in particular, now achieve very high accuracy at standard coverage [Poplin et al., 2018]. The pertinent question is therefore not how to replace such a caller, but under which conditions it still leaves room for improvement, and what can close that gap. A second sequencing technology is a natural candidate. Illumina produces short reads with high per-base accuracy, whereas Oxford Nanopore Technologies (ONT) produces much longer reads with a distinct error profile [Shafin et al., 2021, Kolmogorov et al., 2023]. When both technologies are available for the same sample, each can contribute evidence that the other lacks. Previous studies have shown that combining them improves variant calling, typically by processing both data types within a dedicated caller trained for that purpose [Yu et al., 2023, Gambardella, 2025, Hu et al., 2026].

Such joint approaches are effective, but they require a caller to be built or retrained for each combination of technologies, and again whenever one of the upstream models changes. They also make it difficult to isolate the conditions under which the second technology contributes.

An alternative is to combine the technologies only after each has been processed by its own, existing caller. Such late fusion has practical advantages. The upstream callers are reused as they are, with no retraining, and each can be updated independently. Candidates observed by only one technology can still be handled. The fusion step itself is small, so new strategies can be tested quickly on stored outputs. Whether so simple a scheme recovers a useful part of the multimodal gain, and under which conditions, has not been characterised. At standard coverage, a single technology already supports near-ceiling accuracy, so any multimodal gain is necessarily small; when evidence becomes scarce, for example at reduced coverage, the balance may change.

In this work, we evaluate such a design. Illumina and ONT data are processed separately by their own DeepVariant models, which are left unchanged. For every candidate variant, two outputs are retained from each model: its internal representation and its genotype probabilities. Lightweight heads are then trained to predict the genotype of each candidate from one technology or from both. We refer to this approach as late fusion, because the technologies are combined only after DeepVariant. As single-technology and two-technology heads share the same inputs and training protocol, the difference between them directly measures the contribution of the second technology.

We evaluate this design on Genome in a Bottle (GIAB) samples, with a held-out individual, coverage from 40× to 5× and five training seeds. The evaluation is performed offline: the heads classify the candidates already generated by DeepVariant. We do not evaluate complete variant calls, and we do not claim an end-to-end improvement over DeepVariant.

### Contributions

This paper makes four contributions:

1. A late-fusion design that combines Illumina and ONT at two levels, internal representations or genotype probabilities, without modifying the upstream DeepVariant models.
2. A controlled characterisation of when fusion helps. The gain over single-technology heads is small at 40× and increases as coverage decreases. Most of it occurs at candidates shared across technologies, where fusion mainly corrects the genotype of true variants.
3. A comparison of the two fusion levels. From 40× to 10×, fusing only the genotype probabilities is competitive with fusing the internal representations. At 5×, heads trained at 40× become sensitive to the training seed; probability fusion is the less stable, and the representation-based groupwise head is the most stable.
4. Open resources: the code, the offline datasets and the trained heads, which allow new fusion strategies to be evaluated without re-running DeepVariant.

## 2 Background and Related Work

### 2.1 Deep-learning variant calling

DeepVariant recast germline small-variant calling as an image-classification problem: candidate sites are encoded as multi-channel pileup tensors and assigned a genotype by a convolutional network [Poplin et al., 2018]. Technology-specific models have since extended this approach to long reads, including PEPPER-Margin-DeepVariant for Oxford Nanopore data [Shafin et al., 2021], while Clair3 combines pileup and full-alignment networks for efficient long-read calling [Zheng et al., 2022]. Improvements in nanopore chemistry and basecalling have brought ONT small-variant accuracy close to that of short reads for SNPs, although indels in homopolymers and low-complexity sequence remain more difficult [Kolmogorov et al., 2023]. Other work modifies the caller itself. Gurianova et al. replaced the Inception V3 network of DeepVariant with an EfficientNet model, trained from scratch on Illumina data, and reported higher accuracy with about half the parameters [Gurianova et al., 2026].

Evaluation practice has matured alongside these methods. Benchmarking now relies on GIAB truth sets and confident regions [Zook et al., 2016, Wagner et al., 2022], standardised comparison tools such as hap.py [Krusche et al., 2019], and genomic stratifications that separate easy and difficult regions [Dwarshuis et al., 2024]. The precisionFDA Truth Challenge V2 showed that the relative merits of short- and long-read data depend strongly on genomic context [Olson et al., 2022]. In this landscape, DeepVariant is a natural reference: it is widely used, openly available for both Illumina and ONT data, and already highly accurate at standard coverage.

### 2.2 Combining short- and long-read evidence

Illumina and ONT data have complementary strengths. Short reads offer high per-base accuracy and mature pipelines, whereas long reads span repeats and difficult regions but have a different error profile. Several methods exploit this complementarity by giving a single caller access to both data types. HELLO combines short- and long-read alignments in one deep-learning caller [Ramachandran et al., 2021]. Clair3-MP extends Clair3 with multi-platform input and reports gains for ONT–Illumina data, mainly in difficult regions [Yu et al., 2023]. Gambardella trained hybrid DeepVariant models that process aligned Illumina and Nanopore reads jointly, and showed that shallow hybrid sequencing can match or exceed deeper single-technology sequencing [Gambardella, 2025]. DeepVariant itself provides a hybrid model for PacBio HiFi and Illumina data. The reads of both technologies are merged into one alignment file, and a dedicated model classifies the joint pileups [Carroll, 2020, DeepVariant team, 2025]. This model was first trained for the precisionFDA Truth Challenge V2 [Olson et al., 2022]. DNAscope Hybrid uses long-read information to guide short-read realignment before calling [Hu et al., 2026], and blend-seq augments standard short-read data with low-coverage long reads [Magner et al., 2025].

A recurring observation in this work is that the benefit of a second technology is largest when the coverage of one or both technologies is limited [Yu et al., 2023, Gambardella, 2025, Hu et al., 2026]. All of these approaches, however, integrate the technologies before or within calling. They combine reads or alignments, retrain a dedicated multimodal caller, or both. This makes them powerful, but it also ties the multimodal model to a specific combination of technologies and requires new training whenever one of the upstream models changes.

### 2.3 Late fusion and reuse of learned representations

Combining the outputs of several callers is also established practice. Workflows such as Sarek run several callers in parallel on the same sample [Hanssen et al., 2024], and their calls can then be intersected or put to a vote. Ensemble methods go further and train a meta-classifier on the annotations reported by each caller. VariantMetaCaller, for example, does this with support vector machines [Gézsi et al., 2015]. These methods are a form of late fusion at the level of final calls. They typically combine callers of different design applied to the same sequencing data.

In multimodal machine learning, late fusion combines modalities after each has been processed by its own model, typically at the level of learned features or predictions [Baltrušaitis et al., 2019]. It is a natural choice when strong single-modality models already exist and when some samples lack one of the modalities. A related line of work shows that the intermediate representations of trained networks can support new tasks through lightweight classifiers or probes [Yosinski et al., 2014, Alain and Bengio, 2016]. Models built on such representations may, however, behave unpredictably when the input distribution changes, and models that are equivalent on validation data can differ substantially under shift [Ovadia et al., 2019, D’Amour et al., 2022]. This is directly relevant here, because reduced coverage changes both the evidence per candidate and the composition of the candidate set.

### 2.4 Gap addressed in this work

We do not claim to be the first to combine short- and long-read data for variant calling, nor to combine the outputs of several callers. Three lines of work are close to ours. Hybrid callers combine the technologies before or within calling. Ensemble methods combine the final calls of different callers. Architecture studies change the network of the caller. Our question is narrower: can the two technologies be combined *after* unchanged, technology-specific DeepVariant models, and under which conditions does this help? To our knowledge, no previous work has trained a classifier on the per-candidate outputs of two technology-specific DeepVariant models, either their internal representations or their genotype probabilities, nor characterised how the value of this late fusion changes with coverage and between candidates observed by one or both technologies. This formulation is complementary to joint calling: it keeps the upstream pipelines intact, handles candidates seen by only one technology and allows new fusion strategies to be evaluated without re-running DeepVariant.

## 3 Materials and Methods

The workflow has three stages (Figure 1). First, Illumina and Oxford Nanopore Technologies (ONT) data are processed independently by technology-specific DeepVariant models. Second, their internal representations, predictions and candidate-level metadata are exported into reusable offline datasets. Third, the two datasets are joined at the locus level, after which unimodal and multimodal heads are trained and evaluated without repeating the genomic preprocessing.

**Figure 1:**
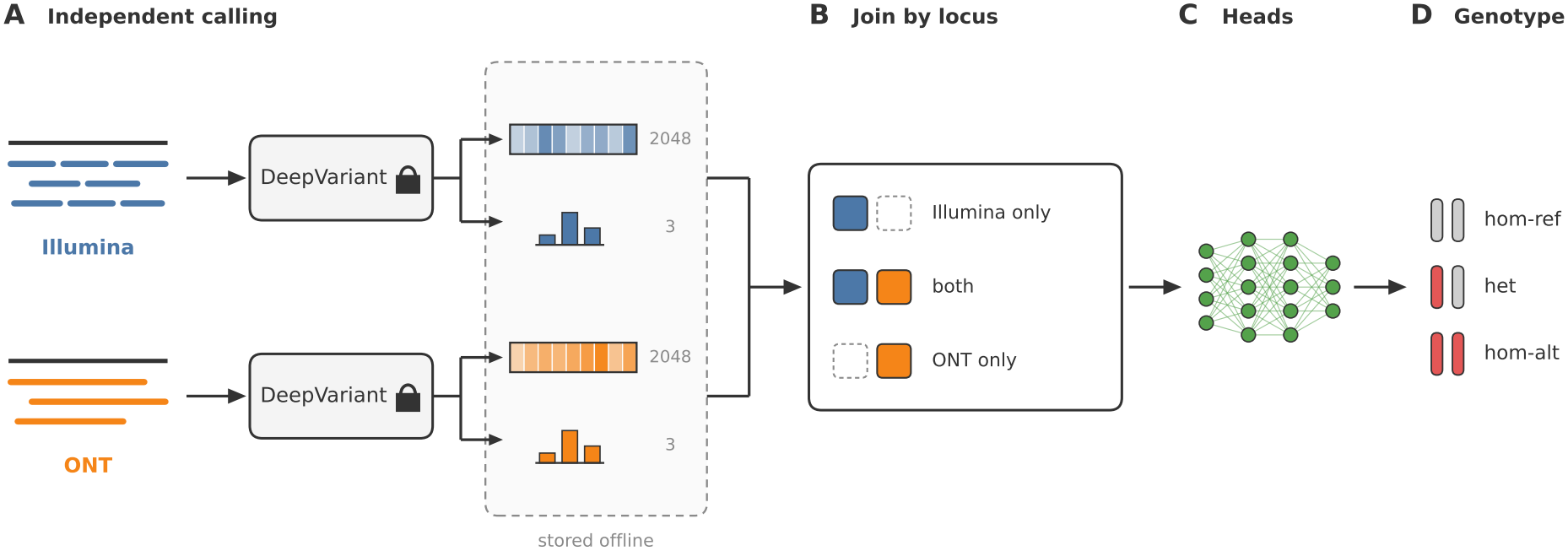
Overview of the late-fusion workflow. (A) Illumina and ONT data are processed independently by unmodified, technology-specific DeepVariant models. For each candidate, the internal representation and the genotype probabilities are stored in reusable offline datasets. (B) The two datasets are joined at the locus level under the singleton-locus rule, which assigns each candidate to an availability group (Illumina only, ONT only, or both) and adds availability masks. (C) Lightweight classification heads (unimodal, Hybrid-S and Hybrid-G) are trained on either the representations or the probabilities. (D) Predicted genotypes are evaluated offline in the Illumina and ONT views against the DeepVariant internal reference on the same candidates.

### 3.1 Experimental data and study design

The study uses Genome in a Bottle (GIAB) reference samples with the corresponding v4.2.1 high-confidence truth sets and confident regions [Zook et al., 2016, Wagner et al., 2022]. The scaled experimental design includes HG002, HG003, HG004 and HG005 and uses data from two complementary technologies: Illumina short reads (the GIAB 2×250 bp data for HG002–HG004 and the 300× HiSeq data for HG005) and ONT long reads (R10.4 chemistry with super-accuracy basecalling, from the ONT Open Data Genome in a Bottle release 2025.01 [Oxford Nanopore Technologies, 2025]). For each individual, the scaled experiments merge two ONT flow cells; the exploratory HG003 study uses a single flow cell. Illumina provides high per-base accuracy, whereas ONT provides substantially longer reads and therefore complementary genomic context.

The experiments are restricted to chromosomes 20 and 21 to keep the analysis computationally manageable. Table 1 summarises the partition of the scaled experiment. HG004 chromosome 20 is a blocked internal test set that is not used for model fitting or configuration selection, and HG005 remains outside model development entirely. The partition avoids candidate-level random splitting and ends in evaluation on a previously unseen individual.

**Table 1:** Data partition of the scaled experiment. Illumina and ONT data for each sample, downsampled to the stated coverage.

| **Data** | **Coverage** | **Use** |
|---|---|---|
| HG002 and HG003, chr20–21 | 40× | Training |
| HG004, chr21 | 40× | Validation and model selection |
| HG004, chr20 | 40× | Blocked internal test |
| HG005, chr20–21 | 40×, 20×, 10×, 5× | Held-out test (unseen individual) |

The main benchmark uses a target coverage of 40× for both sequencing technologies. For each sample and technology, the mean coverage of the original BAM file is estimated with mosdepth [Pedersen and Quinlan, 2018]. The file is then downsampled with samtools view [Danecek et al., 2021] to the target coverage, using a fixed seed for reproducibility. The resulting files are sorted, indexed and their final coverage is checked again with mosdepth.

Additional HG005 files at 20×, 10× and 5× are generated in the same way to evaluate how the models behave when less sequencing information is available at each locus.

An earlier experiment using HG003 chromosome 20 is kept as an exploratory study. In this experiment, the chromosome was divided into contiguous 1-Mb windows to create training, validation and test subsets. Some windows between these subsets were excluded to reduce the risk of data leakage between nearby genomic regions. This experiment was mainly used for initial pipeline development and model exploration. It used the original BAM files without downsampling, with a mean coverage on chromosome 20 of about 49× for Illumina and 41× for ONT (one flow cell), measured with mosdepth.

HG003 chromosome 20 was also used for the initial end-to-end low-coverage evaluation of DeepVariant. In this experiment, DeepVariant generates complete VCF files that are compared with the GIAB truth set using hap.py [Krusche et al., 2019]. This evaluation is kept separate from the offline classification experiments described in the following sections.

### 3.2 DeepVariant representation extraction and offline datasets

Sequencing data from Illumina and ONT are first processed independently with DeepVariant v1.9.0 [Poplin et al., 2018] using technology-specific model configurations. Illumina data are processed with the DeepVariant WGS model, whereas ONT data are processed with the model developed for R10.4 nanopore sequencing. Candidate examples are generated from the aligned sequencing data together with the corresponding GIAB truth VCFs and confident-region BED files. In this way, supervised genotype labels are obtained through the standard DeepVariant training-example generation procedure rather than through a separate project-specific annotation process.

DeepVariant is also used as a feature extractor. For each candidate, a 2048-dimensional representation is obtained from an intermediate layer of the model, together with the three-class logits and probabilities produced during genotype prediction. These representations are stored with the corresponding genotype label and the metadata required to preserve candidate traceability. The retained fields include chromosome, genomic position, locus coordinates, variant type, sequencing technology, reference allele, alternative allele and the alternate-allele indices associated with the example.

The classification task follows the original three-class DeepVariant formulation, distinguishing homozygous reference, heterozygous and homozygous alternate genotypes. Because the labels are derived directly from the GIAB truth sets through the DeepVariant training procedure, the same supervision mechanism is used for all samples and sequencing technologies considered in the study.

The extracted representations are used to construct reusable offline datasets. This separates the computationally expensive DeepVariant processing stage from the training and evaluation of the classification models. Once the representations have been generated, different models can be trained and compared using the same candidate set and the same input information, without repeating the complete DeepVariant inference process.

### 3.3 Late multimodal fusion

Illumina and ONT are first processed independently with their corresponding DeepVariant models. The outputs obtained for each technology are then combined at the genomic-locus level. This late-fusion strategy allows information from both sequencing technologies to be integrated while keeping their initial processing independent.

The multimodal dataset is constructed using a singleton locus policy. A locus is retained only when each sequencing technology contributes at most one candidate. Loci containing multiple Illumina candidates or multiple ONT candidates are excluded before training and evaluation, as their correspondence cannot be established unambiguously under the current fusion procedure.

After this filtering, the dataset contains three possible modality configurations: loci observed only with Illumina, loci observed only with ONT, and loci observed with both technologies. Modality indicators are included for each example to identify which sequencing information is available. When one modality is missing, its input (the 2048-dimensional representation or the genotype log-probabilities; Section 3.5) is replaced with a zero vector of the same size, while the modality indicators allow the model to distinguish missing information from an observed input.

For loci represented by both technologies, there are additional consistency checks. By default, examples are excluded when Illumina and ONT disagree in the supervised genotype label or in the variant type assigned by DeepVariant. Candidate identity information, including chromosome, genomic position, reference allele and alternative allele, is also retained so that differences between both technologies can be traced during analysis, although these differences are not used as a default exclusion criterion.

Because loci with ambiguous candidate correspondence are removed before fusion, the final multimodal dataset represents the subset of candidates preserved by this construction procedure. Therefore, the reported multimodal results correspond to classification within this candidate set and should not be interpreted as an end-to-end evaluation of all candidates generated by DeepVariant.

### 3.4 Availability groups and evaluation views

After fusion, every candidate belongs to one of three availability groups: candidates observed only in Illumina (group 10), only in ONT (group 1), or in both technologies (group 11). Results are reported in two views. The *Illumina view* comprises all candidates with an Illumina candidate (groups 10 and 11), and the *ONT view* all candidates with an ONT candidate (groups 1 and 11). Within a view, every model is evaluated on exactly the same candidates. The DeepVariant reference and the unimodal heads of that view use only the corresponding technology, whereas the fusion heads also use the other technology when it is available.

The composition of the groups differs markedly (Supplementary Section A.3). Candidates observed by a single technology are predominantly hom-ref, whereas candidates observed by both technologies are almost always true variants. In HG005 at 40×, for example, only 239 of the 122,478 group-11 candidates are hom-ref. For group 11, the classification problem is therefore largely one of distinguishing heterozygous from hom-alt variants.

### 3.5 Classification heads

All heads address the three-class task used by DeepVariant (hom-ref, heterozygous or hom-alt) and operate on the outputs of the unmodified DeepVariant models described in Section 3.2.

#### Input types

Two types of input are taken from each DeepVariant model. The first is the 2048-dimensional internal *representation* of the candidate. The second is the genotype *probabilities* that DeepVariant produces for the three classes, used as log-probabilities with a lower bound of 10*^−^*^6^ to avoid infinite values. Because DeepVariant computes these probabilities from the representation, they constitute a compressed summary of the same information. When a technology has no candidate at a locus, its input is set to zero (Section 3.3).

#### Head families

Four heads are trained for each input type:

- *Unimodal Illumina* and *Unimodal ONT*, which use a single technology. The Illumina head is trained on groups 10 and 11, and the ONT head on groups 1 and 11.
- *Hybrid Simple (Hybrid-S)*, which receives the inputs of both technologies together with two availability masks.
- *Hybrid Groupwise (Hybrid-G)*, which receives the same input but uses a separate output layer for each availability group, with the rest of the network shared.

With representations, the hybrid heads receive 4098 features (2048 per technology and two masks); with probabilities, they receive 8 features (3 per technology and two masks). We refer to the hybrid heads collectively as *fusion heads*, and to those trained on probabilities as *probability fusion*. Figure 2 summarises the three architectures.

**Figure 2:**
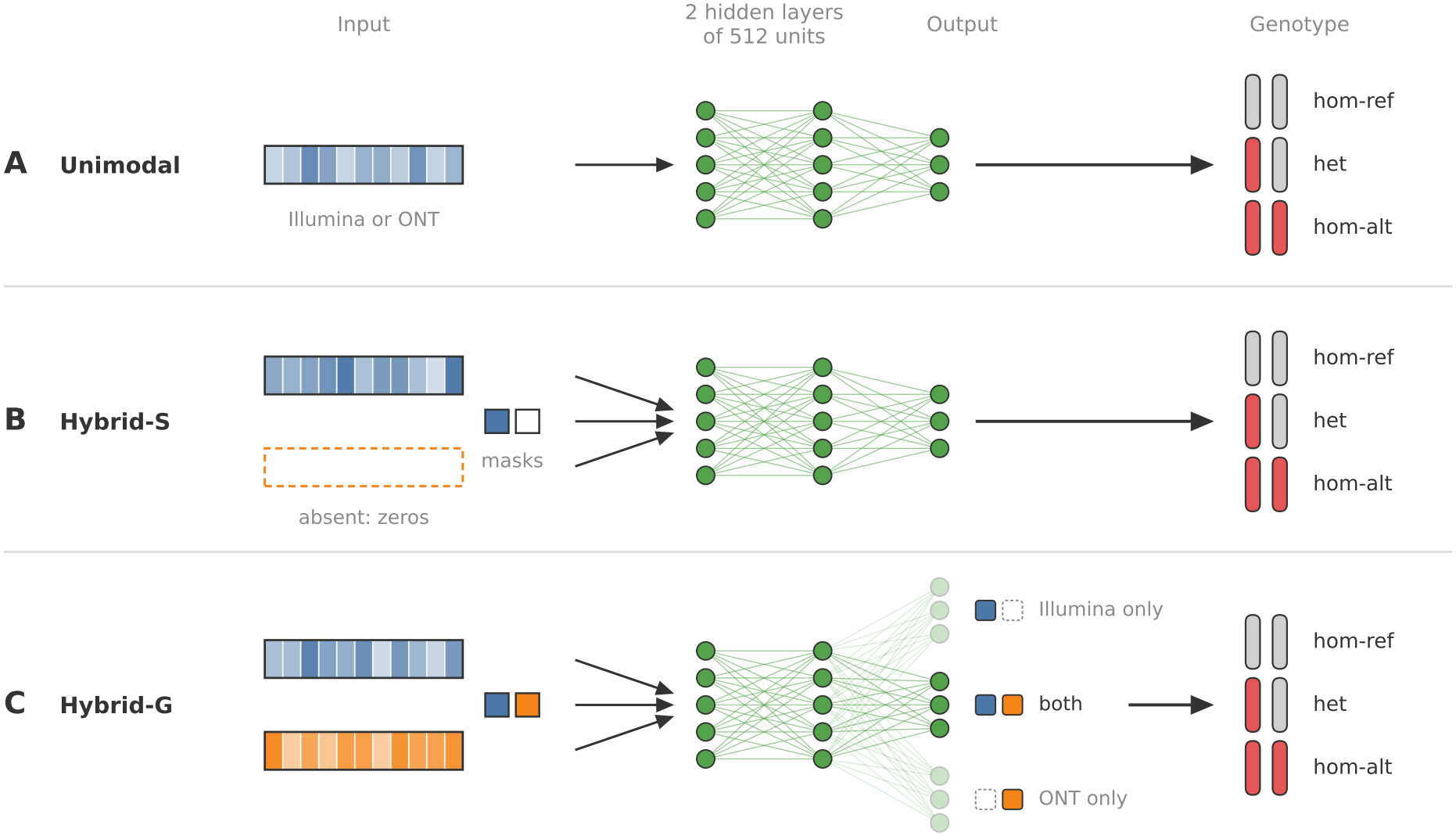
Architecture of the classification heads. (A) Unimodal heads receive the input of a single technology. (B) Hybrid-S concatenates the inputs of both technologies with two availability masks; the input of an absent technology is set to zero. (C) Hybrid-G uses the same input and a shared two-layer trunk, followed by a separate output layer for each availability group (Illumina only, both, ONT only); the output layer corresponding to the candidate’s group is used. Inputs are the internal representations (2048 values per technology) or the genotype probabilities (3 per technology). Panel B is drawn with ONT absent, and panel C for a candidate observed by both technologies. All heads share the same hidden-layer sizes and training protocol.

#### Training

All heads share the same architecture and training protocol: a multilayer perceptron with two hidden layers of 512 units, ReLU activations and a dropout rate of 0.1. Training uses AdamW [Loshchilov and Hutter, 2019] with a learning rate of 3 × 10*^−^*^4^, a weight decay of 5 × 10*^−^*^4^ and a batch size of 2048, for 10 epochs and without class weighting. The checkpoint with the highest macro-F1 on the validation set (HG004 chromosome 21) is retained. Training data comprise HG002 and HG003 chromosomes 20 and 21 at 40×, giving 402,208 candidates for the Illumina heads, 830,445 for the ONT heads and 981,691 for the hybrid heads. Each head is trained with five random seeds (0–4). The two head families therefore differ only in their input.

#### Two-stage variant

A two-stage formulation (variant versus non-variant, followed by genotype assignment) was also evaluated on HG003. As it offered no consistent advantage, it is reported only in Supplementary Section A.1.

### 3.6 Evaluation

The primary evaluation is offline classification of candidates. We report accuracy and macro-averaged precision, recall and F1 over the three genotype classes for each view. Because most values at 40× are close to one, we also report the number of misclassified candidates, which conveys differences more directly than changes in the fourth decimal place of macro-F1.

Within each view, the reference is the genotype predicted by DeepVariant for the same candidates, which we refer to as the *DeepVariant internal reference*. This reference is distinct from the output of the complete DeepVariant pipeline. The only end-to-end evaluation in this work is the supporting HG003 coverage study (Supplementary Section A.2), in which DeepVariant VCF files are compared with the GIAB truth set using hap.py [Krusche et al., 2019].

The contribution of the second technology is measured as the difference between a fusion head and the unimodal head of the same view with the same input type. The difference between a fusion head and the DeepVariant reference combines two effects: retraining the final decision and adding a second technology.

#### Statistical analysis

Results are summarised as the median over the five training seeds, with the range (minimum to maximum). The median is preferred to the mean because, at low coverage, individual seeds can behave very differently from the rest (Section 4.3). The gain from fusion is computed between each fusion head and the unimodal head with the same input type and the same seed.

For the seed-0 models, we additionally estimate 95% confidence intervals for differences in error count and in macro-F1 between pairs of models using a block bootstrap. The genome is divided into non-overlapping 1 Mb blocks, which are resampled with replacement 1000 times to account for correlation between nearby candidates. Exact McNemar tests are applied to the paired correct and incorrect predictions. The bootstrap intervals and seed ranges capture the sampling of candidates and the randomness of training. They do not capture variation between individuals or between downsampling replicates, as a single downsampling seed was used.

## 4 Results

All results refer to the offline classification of DeepVariant candidates. Unless stated otherwise, values are medians over five training seeds, with ranges in brackets. Confidence intervals and McNemar tests refer to the seed-0 models (Section 3.6).

### 4.1 DeepVariant outputs can be reused by new heads

We first verified that the internal representations retain sufficient information to train a separate genotype classifier. On the exploratory HG003 chromosome 20 data, a linear head and a small MLP trained on the representations matched or slightly exceeded the DeepVariant internal reference: the best macro-F1 was 0.9985 for Illumina and 0.9982 for ONT, compared with 0.9977 and 0.9973 (Supplementary Table 5). These differences are small and derive from a single exploratory split and training run. We therefore conclude only that the representations can be reused without returning to the original read data, consistent with the broader observation that intermediate network representations support lightweight downstream classifiers [Alain and Bengio, 2016]. The MLP was retained because it performed well for both technologies and extends naturally to fusion.

### 4.2 At 40×, fusion removes a substantial fraction of the remaining errors

Figure 3 reports macro-F1 on the two test sets at 40×, and Table 2 the corresponding error counts. In this section and the following two, all heads use the internal representations.

**Figure 3:**
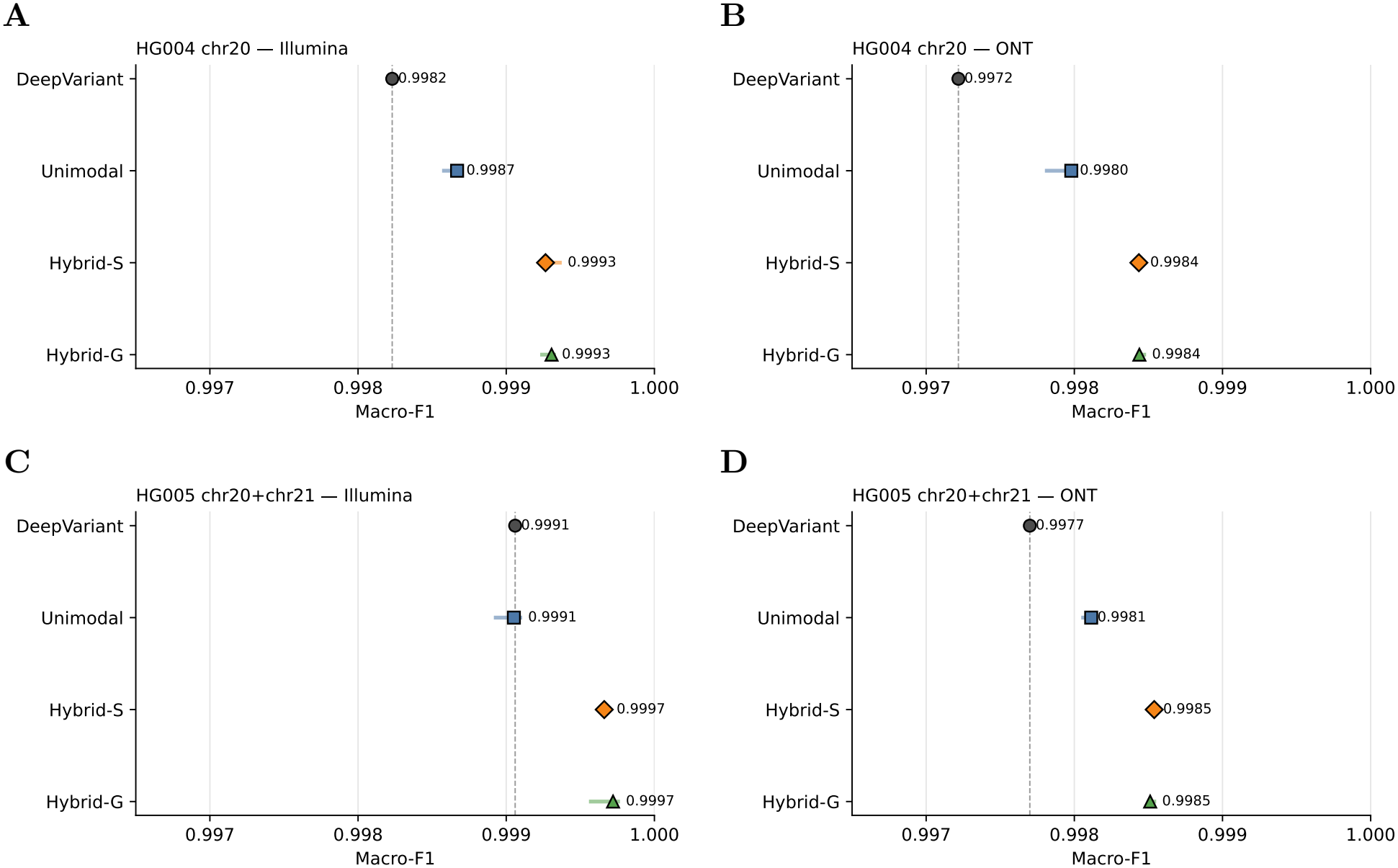
Macro-F1 at 40×. A–B: blocked internal test (HG004 chromosome 20). C–D: held-out individual (HG005 chromosomes 20 and 21). DeepVariant is the internal reference on the same candidates. Unimodal, Hybrid-S and Hybrid-G are heads trained on the internal representations. Markers show the median over five training seeds and bars the range. Table 2 gives the corresponding error counts.

**Table 2:** Misclassified candidates at 40×. Counts per view, on the same candidates for all models. Lower is better. N is the number of candidates in the view. Heads trained on internal representations; median [range] over five training seeds. DeepVariant is a single value.

| **Test set** | **View** | **N** | **DeepVariant** | **Unimodal** | **Hybrid-S** | **Hybrid-G** |
|---|---|---|---|---|---|---|
| HG004 chr20 | Illumina | 126,595 | 245 | 183 [179–197] | 97 [83–106] | 95 [91–106] |
| HG004 chr20 | ONT | 230,798 | 590 | 442 [441–483] | 350 [344–352] | 347 [340–352] |
| HG005 chr20+21 | Illumina | 183,851 | 179 | 180 [169–206] | 64 [56–70] | 53 [44–84] |
| HG005 chr20+21 | ONT | 409,353 | 712 | 598 [597–612] | 469 [464–474] | 474 [462–476] |

All macro-F1 values exceed 0.997, so we compare error counts. In the HG005 Illumina view, the unimodal head misclassified 180 of 183,851 candidates, compared with 64 for Hybrid-S and 53 for Hybrid-G. In the ONT view, errors decreased from 598 to 469 and 474 of 409,353. HG004 showed the same pattern. Overall, fusion removed between approximately 20% and 70% of the errors made by the unimodal head. In all four comparisons, every seed of both fusion heads made fewer errors than the unimodal head trained with the same seed. For the seed-0 models, all bootstrap confidence intervals excluded zero (for example, *−*159 to *−*72 errors for Hybrid-S in the HG005 Illumina view), and all McNemar tests gave *p <* 10*^−^*^18^.

Retraining the final decision alone, through the unimodal heads, already reduced errors relative to the DeepVariant reference in three of the four comparisons; the exception was the HG005 Illumina view (180 versus 179 errors). Adding the second technology reduced errors further in all four comparisons. Hybrid-S and Hybrid-G performed similarly, and neither was superior in all cases.

### 4.3 The benefit of fusion increases as coverage decreases

The heads trained at 40× were then applied, without retraining, to HG005 data downsampled to 20×, 10× and 5×. Because DeepVariant was re-run at each coverage, both the candidate set and the size of each availability group change with coverage (Supplementary Section A.3). This experiment therefore assesses robustness to a coverage-induced change in the data, rather than the behaviour of the same candidates observed with fewer reads.

Figure 4A–B shows macro-F1 as a function of coverage. In the ONT view, the DeepVariant reference declined from 0.9977 at 40× to 0.9613 at 10× and 0.7937 at 5×. In terms of errors, at 5× in the ONT view DeepVariant misclassified 29,071 of 129,460 candidates, the unimodal head 9,825 [8,773–32,727] and Hybrid-G 3,420 [3,063–4,133].

**Figure 4:**
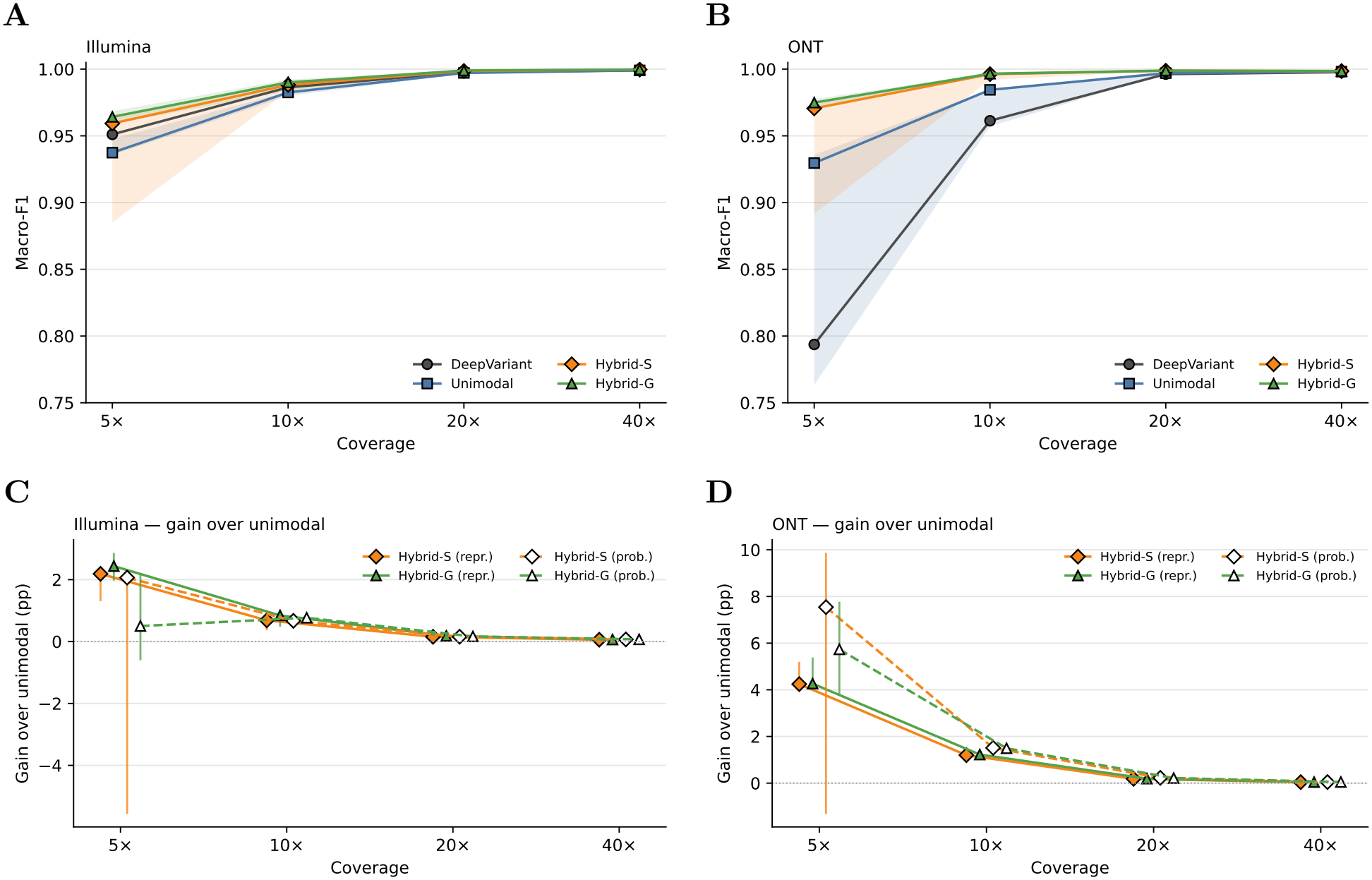
Effect of reduced coverage on HG005 chromosomes 20 and 21. The heads trained at 40× are applied without retraining at 40×, 20×, 10× and 5×. A–B: macro-F1 of the DeepVariant internal reference and of the heads trained on internal representations; lines show the median over five training seeds and shaded areas the range. C–D: gain of each fusion head over the unimodal head with the same input and seed, in percentage points of macro-F1; markers show the median and bars the interquartile range. Filled markers and solid lines: internal representations. Open markers and dashed lines: genotype probabilities.

The Illumina view behaved differently. Here, the unimodal head performed worse than the DeepVariant reference at 20× and below for every seed (at 5×, a median of 0.9374 versus 0.9511), indicating that a head trained only at 40× transfers poorly to low-coverage Illumina data. Hybrid-G nevertheless remained above the reference for every seed at 5× (0.9642 [0.9590–0.9685]).

Figure 4C–D isolates the contribution of fusion as the gain of each fusion head over the unimodal head trained with the same seed. With representations, the median gain was 0.04–0.06 percentage points of macro-F1 at 40×, 0.15–0.19 at 20×, 0.7–1.2 at 10× and 2.2–4.3 at 5×, with the largest gain in the ONT view at 5×. The gain was positive for every seed in 18 of the 20 combinations of test set, view and fusion head; the two exceptions, each involving a single seed, occurred in the Illumina view at 10× and 5×.

At 10× and 5×, the heads also became sensitive to the training seed. At 5× in the ONT view, for example, Hybrid-S made between 3,320 and 15,794 errors depending on the seed. Hybrid-G was the most stable head. The validation set at 40× cannot reveal these differences, because all seeds perform almost identically at that coverage. Per-seed results are reported in Supplementary Section A.5.

### 4.4 Most fusion gains occur at candidates shared across technologies

A fusion head can exploit the second technology only when that technology also produced a candidate at the same locus (group 11). For candidates observed by a single technology (groups 10 and 1), the fusion head receives the same information as the unimodal head, together with a mask indicating that the other technology is absent. Table 3 separates the errors accordingly.

**Table 3:** Errors by availability group. Misclassified candidates on single-technology candidates (Illumina-only in the Illumina view, ONT-only in the ONT view) and on shared candidates (group 11), shown as single / shared. Heads trained on internal representations; median over five training seeds.

| **Test set** | **View** | **N single** | **N shared** | **DeepVariant** | **Unimodal** | **Hybrid-S** | **Hybrid-G** |
|---|---|---|---|---|---|---|---|
| HG004 40× | Illumina | 49,093 | 77,502 | 105 / 140 | 98 / 88 | 69 / 32 | 68 / 27 |
| HG004 40× | ONT | 153,296 | 77,502 | 319 / 271 | 320 / 121 | 317 / 32 | 319 / 27 |
| HG005 40× | Illumina | 61,373 | 122,478 | 64 / 115 | 87 / 89 | 43 / 26 | 33 / 22 |
| HG005 40× | ONT | 286,875 | 122,478 | 449 / 263 | 480 / 117 | 444 / 26 | 454 / 22 |
| HG005 20× | Illumina | 137,519 | 122,486 | 306 / 274 | 495 / 247 | 302 / 64 | 228 / 49 |
| HG005 20× | ONT | 278,573 | 122,486 | 350 / 720 | 440 / 440 | 300 / 64 | 304 / 49 |
| HG005 10× | Illumina | 160,725 | 117,260 | 2,277 / 1,147 | 3,401 / 1,092 | 2,739 / 376 | 2,237 / 252 |
| HG005 10× | ONT | 101,956 | 117,260 | 419 / 6,950 | 489 / 2,677 | 389 / 376 | 411 / 252 |
| HG005 5× | Illumina | 72,669 | 84,414 | 4,536 / 3,100 | 5,046 / 4,416 | 4,552 / 1,862 | 4,412 / 888 |
| HG005 5× | ONT | 45,046 | 84,414 | 2,249 / 26,822 | 2,194 / 7,680 | 2,267 / 1,862 | 2,330 / 888 |

Across all test sets and coverages, most of the gain arose in group 11. At 40× in the HG005 ONT view, errors on candidates observed by both technologies fell from 117 (unimodal) to 26 (Hybrid-S) and 22 (Hybrid-G), whereas errors on ONT-only candidates changed from 480 to 444 and 454. At 5×, errors on shared candidates fell from 7,680 to 888 (Hybrid-G), while errors on ONT-only candidates changed from 2,194 to 2,330. Because the masks take the same value for all group-11 candidates, these gains cannot be attributed to the masks; they reflect the combination of information from both technologies.

The type of error corrected by fusion depends on coverage. At 40×, most errors of the unimodal ONT head on shared candidates were heterozygous variants predicted as hom-ref (a median of 87 of 117), of which Hybrid-G left 4. At 5×, the dominant difficulty was distinguishing heterozygous from hom-alt variants. On shared candidates, the DeepVariant ONT reference predicted 24,542 hom-alt variants as heterozygous, compared with 3,644 for the unimodal head and 214 for Hybrid-G.

Hybrid-G, which has a dedicated output layer for shared candidates, made fewer errors than Hybrid-S on these candidates in every setting. On candidates observed by a single technology, neither head was consistently superior.

### 4.5 Probability fusion is competitive down to 10× but less stable at 5×

A simpler way to combine the technologies is to fuse only the genotype probabilities produced by each DeepVariant model. Table 4 compares the two input types under identical heads, training protocol and seeds.

**Table 4:** Fusion of internal representations and of genotype probabilities. Misclassified candidates in HG005, median over five training seeds, on the same candidates for all models. DV: DeepVariant internal reference. Ranges are given in Supplementary Table 10.

|  |  |  | **Internal representations** |  |  | **Genotype probabilities** |  |  |
| **Coverage** | **View** | **DV** | Unimodal | Hybrid-S | Hybrid-G | Unimodal | Hybrid-S | Hybrid-G |
|---|---|---|---|---|---|---|---|---|
| 40× | Illumina | 179 | 180 | 64 | 53 | 211 | 89 | 81 |
| 40× | ONT | 712 | 598 | 469 | 474 | 609 | 477 | 472 |
| 20× | Illumina | 580 | 742 | 366 | 277 | 805 | 415 | 386 |
| 20× | ONT | 1,070 | 880 | 366 | 356 | 964 | 365 | 374 |
| 10× | Illumina | 3,424 | 4,490 | 3,120 | 2,485 | 4,669 | 3,149 | 2,760 |
| 10× | ONT | 7,369 | 3,166 | 759 | 699 | 3,819 | 670 | 823 |
| 5× | Illumina | 7,636 | 9,872 | 6,414 | 5,610 | 9,000 | 5,778 | 8,156 |
| 5× | ONT | 29,071 | 9,825 | 4,096 | 3,420 | 14,914 | 3,273 | 6,714 |

From 40× to 10×, the two input types gave similar results. In the ONT view at 40× they were almost identical (469 and 474 errors with representations, versus 477 and 472 with probabilities). In the Illumina view, representations were somewhat better (64 and 53 errors, versus 89 and 81). This difference arose from Illumina-only candidates (43 and 33 errors, versus 68 and 58), not from shared candidates, for which both inputs performed alike (26 and 22, versus 21 and 22).

At 5×, the probability heads were considerably less stable across seeds than the representation heads. In the ONT view, probability Hybrid-S made between 3,249 and 25,376 errors, and probability Hybrid-G between 2,927 and 13,570. The best probability-based seeds matched the representation heads, but the worst were markedly poorer. The difference at 5× is therefore one of robustness across training runs rather than of the best accuracy reached.

The unimodal probability heads amount to a retrained version of the DeepVariant decision applied to its own probabilities. They did not improve on the DeepVariant reference in the Illumina view (211 versus 179 errors at 40×), but did so in the ONT view (609 versus 712). With both input types, the fusion heads improved clearly on their unimodal counterparts, indicating that the benefit of the second technology is not specific to the internal representations.

## 5 Discussion

### 5.1 When a second technology helps

A second sequencing technology adds little in absolute terms at 40×, because few errors remain, and considerably more as coverage decreases. This agrees with previous reports that hybrid short- and long-read calling is most beneficial when the coverage of one or both technologies is limited [Yu et al., 2023, Gambardella, 2025, Hu et al., 2026]. Here, the same pattern appears with unmodified single-technology callers and a lightweight fusion step. This suggests that part of the multimodal gain does not require joint processing of the reads. How large that part is cannot be inferred from our data, because we did not compare late fusion with a joint caller.

The gain is concentrated where it would be expected: at loci at which both technologies produced a candidate, and in the genotype of true variants. At low coverage, distinguishing heterozygous from hom-alt genotypes requires sufficient reads supporting each allele; one technology alone may not provide them, whereas the two together often do. We interpret this as consistent with complementary evidence from the two technologies, although the experiments do not demonstrate the mechanism directly.

### 5.2 What fusion requires

From 40× to 10×, probability fusion was competitive with representation fusion at loci observed by both technologies. This suggests that, for these loci, most of the useful information from each technology is already contained in the three probabilities produced by DeepVariant. Probability fusion is thus a strong and inexpensive baseline: it requires only a few values per candidate and could, in principle, be applied to existing DeepVariant runs.

The representations nevertheless offered two advantages. At 40× and 20×, they reduced errors on Illumina-only candidates. For these candidates the fusion head cannot draw on ONT evidence, but it does know that ONT produced no candidate at the locus, and the representations appear to allow this absence to be exploited more effectively than the probabilities do. At 5×, the representation heads were also more stable across training seeds. Because the best probability-based seeds matched them, the weakness of probability fusion at very low coverage appears to be one of robustness rather than of information content. We did not test whether training across coverages removes it.

### 5.3 Robustness to reduced coverage

All heads were trained and selected at 40× only, and at 10× and 5× their performance depended on the training seed. A validation set at 40× cannot reveal this behaviour, because all seeds perform almost identically there. This is an instance of a more general phenomenon: models that are indistinguishable on validation data can diverge under distribution shift [D’Amour et al., 2022, Ovadia et al., 2019]. The practical implication is that a single training run at standard coverage is not sufficient evidence of robustness at low coverage.

The unimodal Illumina head also performed worse than the DeepVariant reference below 40× for every seed. DeepVariant is trained on data spanning a range of coverages, and a head trained at a single coverage appears to lose part of this robustness. Of all heads, Hybrid-G with representations was the most stable. Its separate output layer for each availability group may make it less sensitive to the changes in group composition that accompany reduced coverage. Training heads across several coverages, or averaging predictions over seeds, are straightforward ways to address this limitation.

### 5.4 Late fusion as a modular design

Late fusion leaves the technology-specific DeepVariant models unchanged. The computationally expensive step, running DeepVariant, is performed once, after which new fusion heads can be trained on the stored outputs in less than half an hour on a single GPU. The design also accommodates candidates observed by only one technology, through the availability masks or a group-specific output layer. Late fusion is therefore a complementary alternative to joint calling with a dedicated multimodal model [Gambardella, 2025, Yu et al., 2023]. We did not compare the two approaches directly and make no claim regarding their relative accuracy.

More generally, the results suggest that a multimodal classifier need not be built from the read level: existing callers can serve as building blocks and be combined after the fact. We tested one instance of this idea, two DeepVariant models applied to short and long reads. Within it, combining the genotype probabilities already gave a gain, although an unstable one at very low coverage, and combining the internal representations was more stable. The same principle could extend to other settings: other callers, from which a different intermediate output may be extracted; other pairs of technologies; or two different callers applied to the same technology. None of these was evaluated here. Each would require candidates to be matched across callers, and whether the gains carry over is an open question.

### 5.5 Limitations

The principal limitation is the offline evaluation. The heads classify candidates already generated by DeepVariant, and complete variant calls are neither produced nor benchmarked. The results therefore demonstrate differences in candidate classification, not that a complete pipeline would outperform DeepVariant.

The candidate set is further restricted by the singleton-locus rule (Section 3.3), which removes loci with more than one candidate in either technology. In HG005 at 40×, this removes 5.2% of loci but 21.4% of ONT candidate rows, and the excluded cases are enriched in indels and multi-allelic sites (Supplementary Section A.4). The results do not cover these more difficult cases.

The study is limited to chromosomes 20 and 21 and to four GIAB individuals, three of whom belong to the same family, and difficult genomic regions were not evaluated separately [Dwarshuis et al., 2024]. In the coverage experiment, both technologies were downsampled to the same coverage with a single downsampling seed; asymmetric settings, such as standard Illumina coverage combined with low ONT coverage, were not tested. All heads were trained at 40× only, which made their behaviour at low coverage dependent on the training seed. Finally, fusion assumes that both technologies are available for the same sample, and we make no claim regarding cost or clinical utility.

### 5.6 Future work

Four extensions follow from these limitations and from the modular design. The first is a fusion procedure that retains all candidates by matching Illumina and ONT candidates at the allele rather than the locus level. The second is an end-to-end evaluation, for which probability fusion is a natural starting point because it requires only the genotype probabilities of two DeepVariant runs; candidates that the fusion step cannot handle could retain the original DeepVariant call. The third is a broader coverage study, with different coverage for each technology and heads trained across several coverages, which should also reduce sensitivity to the training seed. The fourth is to test the same scheme beyond two DeepVariant models: with other callers, with other pairs of technologies, or with several callers applied to the same technology.

## 6 Conclusion

We asked when a second sequencing technology improves on a strong variant caller, and whether this can be achieved without modifying the caller. Illumina and ONT data were combined after their own DeepVariant models by lightweight classification heads. Within the offline candidate set studied here, fusion reduced errors at all coverages. The gain was small at 40×, where few errors remain, and much larger at reduced coverage. It occurred mostly at candidates shared across technologies, where fusion mainly corrected the genotype of true variants. Down to 10×, fusing only the DeepVariant genotype probabilities was competitive with fusing the internal representations; at 5×, heads trained at 40× became sensitive to the training seed, probability fusion was the less stable and the representation-based groupwise head was the most stable. Late fusion is therefore a simple and modular means of exploiting a second technology when the evidence from a single technology is weak. More broadly, these results suggest that existing callers can be combined after the fact, without building a joint caller from the read level. We showed this only for two DeepVariant models with short and long reads; whether it extends to other callers and other combinations remains to be tested.

## Data and code availability

All sequencing data used in this study are publicly available. Illumina data for HG002–HG005 and the GIAB v4.2.1 truth sets and confident regions were obtained from the Genome in a Bottle FTP repository (https://ftp-trace.ncbi.nlm.nih.gov/ReferenceSamples/giab/). ONT data were obtained from the Oxford Nanopore Technologies Open Data Genome in a Bottle release 2025.01 [Oxford Nanopore Technologies, 2025]. The code for data preparation, DeepVariant processing, dataset construction, training of the classification heads, prediction export and statistical analysis is available at https://github.com/Lmmp-02/late-fusion-variant-calling (release v1.0.0), together with the configuration files, the analysis result files and the scripts used to generate the figures and tables. Reproducibility artefacts are archived openly on Zenodo under CC BY 4.0 at https://doi.org/10.5281/zenodo.23804373. The archive contains the prediction dumps for the five evaluation sets, checkpoints for the 40 classification heads (four canonical seed-0 runs and 36 additional paper runs), and the seven singleton-locus multimodal datasets used in the scaled experiments. Together with the repository, these artefacts support regeneration of the paper tables and figures, exact recomputation of the analysis CSVs from the archived predictions, and retraining and re-evaluation of the lightweight heads from the archived multimodal datasets. The repository also documents how to reconstruct those datasets from the public GIAB and ONT inputs with DeepVariant v1.9.0; this reconstruction has not been re-run outside the original computing environment. All custom-model results remain offline, candidate-level evaluations of the singleton-locus candidate set and do not constitute an end-to-end variant-calling comparison with DeepVariant.

## Ethics statement

This study used only publicly available human sequencing data from the Genome in a Bottle Consortium and the Oxford Nanopore Technologies Open Data programme. The GIAB samples come from the Personal Genome Project, whose participants consented to broad use and public release of their data [Zook et al., 2016]. No new samples or personal data were collected for this study. No ethics approval was required for this secondary analysis of public data.

## Use of large language models

The authors used AI tools (Claude Opus 5.5, Anthropic) to assist with language editing, code review and data analysis. All authors reviewed all output and take full responsibility for the content of this manuscript.

## Author contributions

Conceptualisation, J.L., L.M., M.S., A.B. and E.A.; methodology, J.L. and L.M.; software, J.L. and L.M.; investigation, J.L. and L.M.; formal analysis, J.L. and L.M.; data curation, J.L. and L.M.; visualisation, J.L.; writing – original draft, J.L., L.M. and M.S.; writing – review and editing, J.L., L.M., M.S., A.B. and E.A.; supervision, A.B. and E.A.; project administration, A.B. and E.A.; funding acquisition, A.B. and E.A. All authors have read and approved the final version of the manuscript.

## A Supplementary Material

### A.1 Exploratory HG003 chromosome 20 analyses

The exploratory HG003 chromosome 20 study (Section 3.1) was used to develop the pipeline and to select the head architecture before the scaled experiments. Its single-technology results are given in Table 5. The same study included preliminary Hybrid-S and Hybrid-G heads trained on representations, whose behaviour was consistent with that observed in the scaled evaluation.

**Table 5:** Exploratory representation-level classification on HG003 chromosome 20. Metrics are computed over the preserved offline candidate universe. Linear Probe and MLP Probe operate on extracted DeepVariant representations and are compared with the internal DeepVariant genotype prediction. The experiment evaluates representation reuse rather than end-to-end VCF performance.

| **Technology** | **Classifier** | **Accuracy** | **Macro-P** | **Macro-R** | **Macro-F1** |
|---|---|---|---|---|---|
| Illumina | DeepVariant internal | 0.9975 | 0.9976 | 0.9978 | 0.9977 |
| Illumina | Linear Probe | 0.9984 | 0.9985 | 0.9986 | 0.9985 |
| Illumina | MLP Probe | 0.9980 | 0.9982 | 0.9982 | 0.9982 |
| ONT | DeepVariant internal | 0.9980 | 0.9984 | 0.9963 | 0.9973 |
| ONT | Linear Probe | 0.9983 | 0.9974 | 0.9975 | 0.9974 |
| ONT | MLP Probe | 0.9986 | 0.9989 | 0.9975 | 0.9982 |

A two-stage formulation was also evaluated, in which a first stage separates variant from non-variant candidates and a second stage assigns the genotype. Table 6 compares it with direct three-class classification. Without calibration, the two-stage heads recovered almost all variants but at the cost of a large increase in false positives. With calibration, they approached but did not exceed the direct heads. Direct three-class classification was therefore retained for all subsequent experiments.

**Table 6:** Direct versus two-stage classification on HG003 chromosome 20 (exploratory). Hybrid heads trained on internal representations, single training run. Variant recall, false positives (FP) and false negatives (FN) refer to the binary variant/non-variant decision.

| **Head** | **Calibration** | **Macro-F1** | **Variant recall** | **FP** | **FN** |
|---|---|---|---|---|---|
| Hybrid-S, direct (3 classes) | – | 0.99845 | 0.99632 | 6 | 29 |
| Hybrid-S, two-stage | none | 0.98791 | 0.99987 | 291 | 1 |
| Hybrid-S, two-stage | stage 1 | 0.99827 | 0.99670 | 13 | 26 |
| Hybrid-S, two-stage | 3-class | 0.99845 | 0.99582 | 2 | 33 |
| Hybrid-G, direct (3 classes) | – | 0.99862 | 0.99683 | 6 | 25 |
| Hybrid-G, two-stage | none | 0.99122 | 0.99987 | 211 | 1 |
| Hybrid-G, two-stage | stage 1 | 0.99421 | 0.99949 | 134 | 4 |
| Hybrid-G, two-stage | 3-class | 0.99854 | 0.99645 | 5 | 28 |

### **A.2** End-to-end DeepVariant coverage benchmark on HG003 chromosome 20

To motivate the coverage experiments, DeepVariant was run end to end on HG003 chromosome 20 after downsampling each technology to 30×, 15×, 10× and 5×. The resulting VCF files were compared with the GIAB v4.2.1 truth set using hap.py [Krusche et al., 2019]. This analysis operates at a different level of the pipeline from the candidate-level evaluation in the main text and is reported only as context (Table 7). Accuracy declined steeply below 15× for both technologies, and more strongly for indels than for SNPs. ONT indel calling was the most affected, with an F1 of 0.887 at 30× and 0.532 at 5×.

**Table 7:**
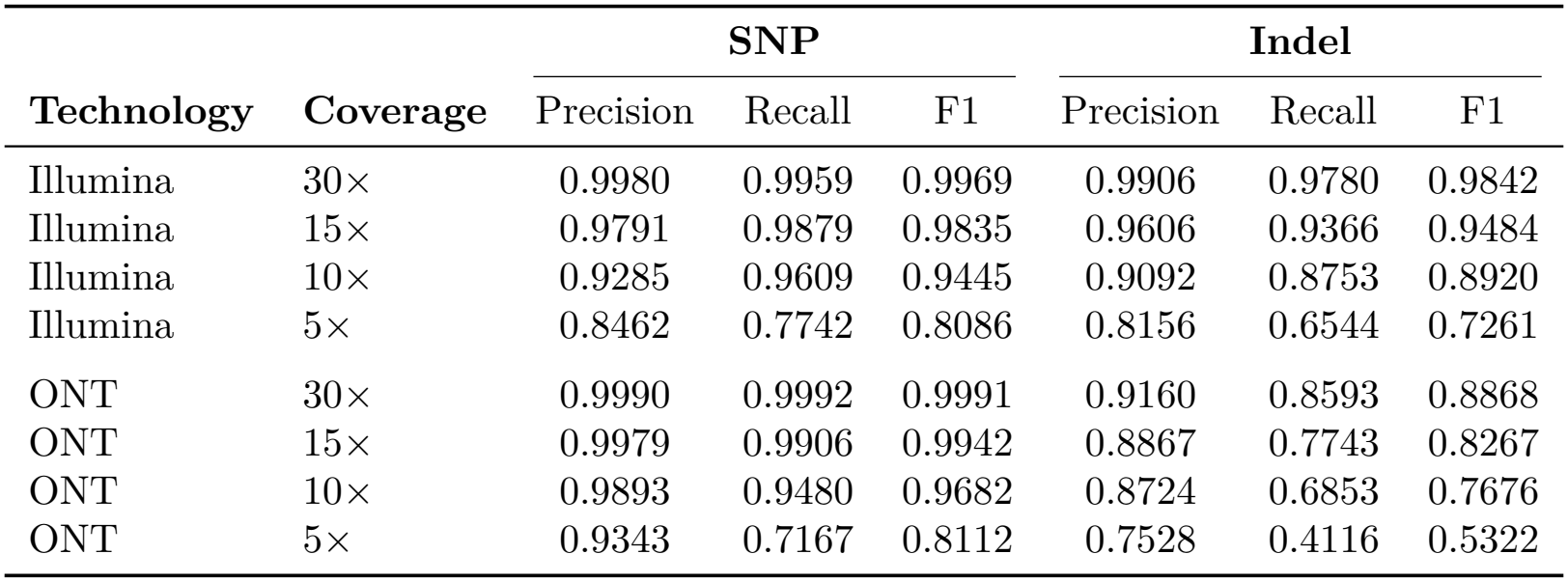
End-to-end DeepVariant results on HG003 chromosome 20 at reduced coverage. hap.py comparison with the GIAB v4.2.1 truth set. ONT data from a single flow cell.

### **A.3** Composition of the availability groups

Table 8 reports the size and genotype composition of each availability group for every test set. At 40× and 20×, single-technology candidates are almost exclusively hom-ref, whereas candidates observed by both technologies are almost exclusively true variants. As coverage decreases, the composition changes: at 5×, a substantial proportion of single-technology candidates are true variants, because the other technology more often fails to produce a candidate. This change in composition is one reason why the coverage experiment represents a shift in the data rather than a simple loss of reads (Section 4.3). Because group 11 contains very few hom-ref candidates, three-class macro-F1 is not informative within this group, and the main text reports error counts and error types instead.

**Table 8:** Size and genotype composition of the availability groups. Percentages of hom-ref, heterozygous and hom-alt candidates according to the GIAB-derived labels.

| **Test set** | **Group** | **N** | **Hom-ref (%)** | **Het (%)** | **Hom-alt (%)** |
|---|---|---|---|---|---|
| HG004 40× | Illumina only (10) | 49,093 | 94.9 | 3.3 | 1.8 |
|  | ONT only (1) | 153,296 | 99.6 | 0.3 | 0.1 |
|  | Both (11) | 77,502 | 0.3 | 65.2 | 34.5 |
| HG005 40× | Illumina only (10) | 61,373 | 96.1 | 2.2 | 1.7 |
|  | ONT only (1) | 286,875 | 99.8 | 0.2 | 0.0 |
|  | Both (11) | 122,478 | 0.2 | 55.8 | 44.0 |
| HG005 20× | Illumina only (10) | 137,519 | 98.4 | 0.9 | 0.7 |
|  | ONT only (1) | 278,573 | 99.8 | 0.2 | 0.1 |
|  | Both (11) | 122,486 | 0.3 | 55.6 | 44.1 |
| HG005 10× | Illumina only (10) | 160,725 | 97.0 | 2.7 | 0.4 |
|  | ONT only (1) | 101,956 | 96.6 | 3.1 | 0.3 |
|  | Both (11) | 117,260 | 0.1 | 53.4 | 46.5 |
| HG005 5× | Illumina only (10) | 72,669 | 72.2 | 23.5 | 4.3 |
|  | ONT only (1) | 45,046 | 65.8 | 28.8 | 5.3 |
|  | Both (11) | 84,414 | 0.0 | 40.5 | 59.4 |

### **A.4** Singleton-locus candidate-set audit

The singleton-locus rule (Section 3.3) retains a locus only when each technology contributes at most one candidate. Table 9 quantifies its effect on HG005 at 40×. The rule removes a small fraction of loci but a larger fraction of ONT candidate rows, because ONT more often produces several candidates at the same locus, particularly for indels and multi-allelic sites. The results in the main text therefore refer to the retained candidate set only. A fusion procedure that matches candidates at the allele level, with a fallback to the original DeepVariant call for unmatched candidates, is discussed as future work.

**Table 9:** Effect of the singleton-locus rule on HG005 chromosomes 20 and 21 at 40×.

| **Unit** | **Before** | **Retained** | **Excluded (%)** |
|---|---|---|---|
| Unique loci | 496,911 | 471,027 | 5.2 |
| Illumina candidate rows | 190,611 | 184,152 | 3.4 |
| ONT candidate rows | 520,983 | 409,654 | 21.4 |
| All candidate rows | 711,594 | 593,806 | 16.6 |

### **A.5** Results per training seed

Table 10 reports the number of misclassified candidates for all heads, as median [range] over five training seeds, per view and on the same candidates for all models.

**Table 10:** Misclassified candidates per input type, median [range] over five training seeds. Repr.: internal representations. Prob.: genotype probabilities. Ill.: Illumina view.

| **Test set** | **View** | **Input** | **Unimodal** | **Hybrid-S** | **Hybrid-G** |
|---|---|---|---|---|---|
| HG004 40× | Ill. | Repr. | 183 [179–197] | 97 [83–106] | 95 [91–106] |
| HG004 40× | Ill. | Prob. | 206 [206–212] | 136 [133–150] | 133 [123–152] |
| HG004 40× | ONT | Repr. | 442 [441–483] | 350 [344–352] | 347 [340–352] |
| HG004 40× | ONT | Prob. | 501 [496–515] | 360 [357–364] | 360 [354–360] |
| HG005 40× | Ill. | Repr. | 180 [169–206] | 64 [56–70] | 53 [44–84] |
| HG005 40× | Ill. | Prob. | 211 [210–222] | 89 [58–112] | 81 [51–98] |
| HG005 40× | ONT | Repr. | 598 [597–612] | 469 [464–474] | 474 [462–476] |
| HG005 40× | ONT | Prob. | 609 [601–614] | 477 [461–480] | 472 [457–481] |
| HG005 20× | Ill. | Repr. | 742 [687–907] | 366 [293–447] | 277 [187–695] |
| HG005 20× | Ill. | Prob. | 805 [774–823] | 415 [217–487] | 386 [151–412] |
| HG005 20× | ONT | Repr. | 880 [875–980] | 366 [343–406] | 356 [341–400] |
| HG005 20× | ONT | Prob. | 964 [958–969] | 365 [345–388] | 374 [364–401] |
| HG005 10× | Ill. | Repr. | 4,490 [4,272–5,195] | 3,120 [2,625–4,025] | 2,485 [2,014–4,554] |
| HG005 10× | Ill. | Prob. | 4,669 [4,581–4,738] | 3,149 [1,813–3,961] | 2,760 [1,080–3,104] |
| HG005 10× | ONT | Repr. | 3,166 [3,118–8,035] | 759 [696–1,525] | 699 [604–964] |
| HG005 10× | ONT | Prob. | 3,819 [3,666–7,335] | 670 [606–2,075] | 823 [619–1,194] |
| HG005 5× | Ill. | Repr. | 9,872 [8,183–10,183] | 6,414 [5,792–18,150] | 5,610 [4,943–6,434] |
| HG005 5× | Ill. | Prob. | 9,000 [8,760–9,641] | 5,778 [4,868–27,207] | 8,156 [4,275–14,967] |
| HG005 5× | ONT | Repr. | 9,825 [8,773–32,727] | 4,096 [3,320–15,794] | 3,420 [3,063–4,133] |
| HG005 5× | ONT | Prob. | 14,914 [14,251–30,515] | 3,273 [3,249–25,376] | 6,714 [2,927–13,570] |

## References

Guillaume Alain and Yoshua Bengio. Understanding intermediate layers using linear classifier probes. *arXiv preprint arXiv:1610.01644*, 2016.

Tadas Baltrušaitis, Chaitanya Ahuja, and Louis-Philippe Morency. Multimodal machine learning: a survey and taxonomy. IEEE Transactions on Pattern Analysis and Machine Intelligence, 41(2): 423–443, 2019. doi: 10.1109/TPAMI.2018.2798607.

Andrew Carroll. Improving the accuracy of genomic analysis with DeepVariant 1.0. Google Research Blog, https://research.google/blog/improving-the-accuracy-of-genomic-analysis-with-deepvariant-10, 2020. Accessed 27 November 2026.

Alexander D’Amour et al. Underspecification presents challenges for credibility in modern machine learning. Journal of Machine Learning Research, 23(226):1–61, 2022.

Petr Danecek et al. Twelve years of SAMtools and BCFtools. GigaScience, 10(2):giab008, 2021. doi: 10.1093/gigascience/giab008.

DeepVariant team. Using the DeepVariant hybrid model for calling on PacBio and Illumina data together. DeepVariant documentation, release 1.9, https://github.com/google/deepvariant/blob/r1.9/docs/deepvariant-hybrid-case-study.md, 2025. Accessed 27 November 2026.

N. Dwarshuis et al. The GIAB genomic stratifications resource for human reference genomes. Nature Communications, 15:9029, 2024. doi: 10.1038/s41467-024-53260-y.

Gennaro Gambardella. Joint processing of long- and short-read sequencing data with deep learning improves variant calling. Cell Reports Methods, 5(7):101107, 2025. doi: 10.1016/j.crmeth.2025.101107.

András Gézsi et al. VariantMetaCaller: automated fusion of variant calling pipelines for quantitative, precision-based filtering. BMC Genomics, 16:875, 2015. doi: 10.1186/s12864-015-2050-y.

Anastasiia Gurianova, Anastasiia Pestruilova, Aleksandra Beliaeva, Artem Kasianov, Liudmila Mikhailova, Egor Guguchkin, and Evgeny Karpulevich. Rethinking DeepVariant: Efficient neural architectures for intelligent variant calling. International Journal of Molecular Sciences, 27(1): 513, 2026. doi: 10.3390/ijms27010513.

Friederike Hanssen, Maxime U. Garcia, Lasse Folkersen, Anders Sune Pedersen, Francesco Lescai, Susanne Jodoin, Edmund Miller, Matthias Seybold, Oskar Wacker, Nicholas Smith, Gisela Gabernet, and Sven Nahnsen. Scalable and efficient DNA sequencing analysis on different compute infrastructures aiding variant discovery. NAR Genomics and Bioinformatics, 6(2): lqae031, 2024. doi: 10.1093/nargab/lqae031.

Jinnan Hu, Donald Freed, Hanying Feng, Hong Chen, Zhipan Li, and Haodong Chen. A novel and accelerated method for integrated alignment and variant calling from short and long reads. Frontiers in Bioinformatics, 5:1691056, 2026. doi: 10.3389/fbinf.2025.1691056.

Mikhail Kolmogorov, Kimberley J. Billingsley, Mira Mastoras, Melissa Meredith, Jean Monlong, Ryan Lorig-Roach, Mobin Asri, Pilar Alvarez Jerez, Laksh Malik, Ramita Dewan, Xylena Reed, Rylee M. Genner, Kensuke Daida, Sairam Behera, Kishwar Shafin, Trevor Pesout, Jeshuwin Prabakaran, Paolo Carnevali, Jianzhi Yang, Arang Rhie, Sonja W. Scholz, Bryan J. Traynor, Karen H. Miga, Miten Jain, Winston Timp, Adam M. Phillippy, Mark Chaisson, Fritz J. Sedlazeck, Cornelis Blauwendraat, and Benedict Paten. Scalable Nanopore sequencing of human genomes provides a comprehensive view of haplotype-resolved variation and methylation. Nature Methods, 20(10):1483–1492, 2023. doi: 10.1038/s41592-023-01993-x.

Peter Krusche et al. Best practices for benchmarking germline small-variant calls in human genomes. Nature Biotechnology, 37(5):555–560, 2019. doi: 10.1038/s41587-019-0054-x.

Ilya Loshchilov and Frank Hutter. Decoupled weight decay regularization. In International Conference on Learning Representations, 2019.

Ricky Magner, Fabio Cunial, Sumit Basu, Ron Paulsen, Scott Saponas, Megan Shand, Niall Lennon, and Eric Banks. Blended length genome sequencing (blend-seq): Combining short reads with low-coverage long reads to maximize variant discovery. bioRxiv *preprint*, 2025. doi: 10.1101/2024.11.01.621515.

Nathan D. Olson et al. PrecisionFDA Truth Challenge V2: Calling variants from short and long reads in difficult-to-map regions. Cell Genomics, 2(5):100129, 2022. doi: 10.1016/j.xgen.2022.100129.

Yaniv Ovadia et al. Can you trust your model’s uncertainty? Evaluating predictive uncertainty under dataset shift. In Advances in Neural Information Processing Systems, volume 32, 2019.

Oxford Nanopore Technologies. Genome in a Bottle data release 2025.01. ONT Open Data, https://epi2me.nanoporetech.com/giab-2025.01/; data at s3://ont-open-data/giab_2025.01/, 2025. Released 5 January 2025; accessed April 2026.

Brent S. Pedersen and Aaron R. Quinlan. Mosdepth: quick coverage calculation for genomes and exomes. Bioinformatics, 34(5):867–868, 2018. doi: 10.1093/bioinformatics/btx699.

Ryan Poplin et al. A universal SNP and small-indel variant caller using deep neural networks. Nature Biotechnology, 36(10):983–987, 2018. doi: 10.1038/nbt.4235.

Anand Ramachandran, Steven S. Lumetta, Eric W. Klee, and Deming Chen. HELLO: improved neural network architectures and methodologies for small variant calling. BMC Bioinformatics, 22(1):404, 2021. doi: 10.1186/s12859-021-04311-4.

Kishwar Shafin et al. Haplotype-aware variant calling with PEPPER-Margin-DeepVariant enables high accuracy in nanopore long-reads. Nature Methods, 18(11):1322–1332, 2021. doi: 10.1038/s41592-021-01299-w.

Justin Wagner et al. Benchmarking challenging small variants with linked and long reads. Cell Genomics, 2(5):100128, 2022. doi: 10.1016/j.xgen.2022.100128.

Jason Yosinski, Jeff Clune, Yoshua Bengio, and Hod Lipson. How transferable are features in deep neural networks? In Advances in Neural Information Processing Systems, volume 27, 2014.

Huijing Yu et al. Boosting variant-calling performance with multi-platform sequencing data using Clair3-MP. BMC Bioinformatics, 24:316, 2023. doi: 10.1186/s12859-023-05434-6.

Zhenxian Zheng, Shumin Li, Junhao Su, Amy Wing-Sze Leung, Tak-Wah Lam, and Ruibang Luo. Symphonizing pileup and full-alignment for deep learning-based long-read variant calling. Nature Computational Science, 2(12):797–803, 2022. doi: 10.1038/s43588-022-00387-x.

Justin M. Zook et al. Extensive sequencing of seven human genomes to characterize benchmark reference materials. Scientific Data, 3:160025, 2016. doi: 10.1038/sdata.2016.25.

